# Polar diatoms converge on a common thylakoid lipid response as light fades towards the polar night

**DOI:** 10.64898/2026.12.03.771035

**Authors:** Arthur Plassart, Rory Burke, Sébastien Guérin, Lucas Place, Flavienne Bruyant, Marion Schilling, Mathilde Simon, Mathilde Louwagie, Léna Bodiguel, Chris Bowler, Marcel Babin, Juliette Jouhet, Eric Maréchal

## Abstract

- In polar oceans, shortening days reduce light availability for phytoplankton. Diatom persistence requires functional photosynthetic membranes as photon supply approaches its lower limit for photosynthetic growth. We asked whether polar diatoms share a common glycerolipid response to declining irradiance.
- We first characterized polar diatoms spanning pennate and centric lineages, *Fragilariopsis cylindrus*, *Chaetoceros neogracile*, *C. gelidus* and *Thalassiosira gravida*, with *Phaeodactylum tricornutum* as a temperate reference. The polar species were acclimated across a 30-fold irradiance gradient down to 0.3 µmol photons m^-2^ s^-1^, close to the estimated growth compensation point of *F. cylindrus*.
- Despite contrasting glycerolipidomes, all diatoms retained the same metabolic architecture, with polyunsaturation of 16-carbon acyl chains in the plastid and synthesis of 20+ very-long chain polyunsaturated fatty acids outside it, in the endomembrane system. *F. cylindrus* differs from by several features, including C20+ PUFA in its storage lipids.
- Declining irradiance shifted monogalactosyldiacylglycerol (MGDG) from species with two 16-carbon chains towards species pairing a 16-carbon chain with eicosapentaenoic acid (EPA, 20:5), in particular 20:5/16:4. EPA was maintained independently of the extraplastidal pool of ≥20-carbon PUFA.
- At the lower limit of phototrophic growth diatoms continue to reconfigure thylakoid lipids, thus ensuring membrane modulation. We have identified three putative molecular control points for this strategy.

## Introduction

The Arctic Ocean exposes planktonic algae to an annual light regime spanning more than eight orders of magnitude between the polar night of winter and the midnight sun of summer (Cohen *et al*., 2020), further modulated by the presence of snow-covered sea ice. Polar algae grow well below a few µmol photons m^-2^ s^-1^ (Plassart *et al*., 2026; García *et al*., 2026; Babin *et al*., 2026). Net accumulation of chlorophyll a has been recorded beneath first-year ice at less than 0.17 µmol photons m^-2^ s^-1^ (Hancke *et al*., 2018) and carbon fixation by ice-algal assemblages has been reported down to 0.36 µmol photons m^-2^ s^-1^ (Mock & Gradinger, 1999). More recent field studies report net growth beneath the ice of Baffin Bay as early as February (Randelhoff *et al*., 2020), and the onset of chlorophyll *a* accumulation in the Central Arctic at 0.04 ± 0.02 µmol photons m^-2^ s^-1^ (Hoppe *et al*., 2024). The physiological response to this extreme light range has recently been studied in the sympagic-planktonic polar diatom *Fragilariopsis cylindrus* revealing a light compensation point for cell division at 0.18 ± 0.11 µmol photons m^-2^ s^-1^ (Plassart *et al*., 2026). However, between 1 and 0.1 µmol of photons m^-2^ s^-1^, photosynthesis remains possible and cells do not treat dim light as darkness nor enter the catabolic hypometabolism induced by prolonged darkness (Kennedy *et al*., 2019; Joli *et al*., 2024). Polar algae pass through this range twice a year: downwards as the polar night approaches and upwards when the light returns (Castellani *et al*., 2022) and the extent to which this state is shared among polar diatoms remains unknown.

At the community level, this extreme seasonality structures the growth and succession of Arctic phytoplankton (Ardyna & Arrigo, 2020; Benoît-Gagné *et al*., 2024; Leu *et al*., 2015). Diatoms are major components of polar sea ice and pelagic communities and occupy distinct seasonal niches (Gosselin *et al*., 1997; Van Leeuwe *et al*., 2018; Ardyna & Arrigo, 2020; Pierella Karlusich *et al*., 2025). Early ice-associated and under-ice communities are often dominated by pennate diatoms such as *Fragilariopsis sp.*, whereas centric genera including *Chaetoceros sp.* and *Thalassiosira sp.* become prominent towards the marginal ice zone and open water (Booth *et al*., 2002; Leu *et al*., 2015; Balzano *et al*., 2017; Lafond *et al*., 2019; Chitkara *et al*., 2024). This seasonal succession is well explained by the capacity of these taxa to dominate distinct light niches across this extreme range of light conditions (Croteau *et al*., 2022, 2026). These light niches have been characterised through photosynthetic performance, whereas the membrane properties that support it have received little attention so far. The processes that sustain photosynthesis under low irradiance, light harvesting, photoprotection and electron transport operate within the thylakoid membrane and depend on its lipid environment (Lepetit *et al*., 2012; Boudière *et al*., 2014; Goss & Latowski, 2020). Glycerolipid remodelling may therefore provide an additional level of acclimation to the combined constraints of low temperature and extreme light limitation.

Glycerolipids are formed by a glycerol backbone (3 carbons) esterified to two fatty acids (FA), referred to as acyl chains, the third position carrying a polar head group in membrane lipids or a third FA in triacylglycerols (TAG) (**Fig. 1**). Diatom plastid membranes are dominated by four classes conserved across oxygenic photosynthetic lineages, the galactolipids monogalactosyldiacylglycerol (MGDG), the digalactosyldiacylglycerol (DGDG), the anionic lipids sulfoquinovosyldiacylglycerol (SQDG) and phosphatidylglycerol (PG), which form the thylakoid membrane and contribute to the organisation of the pigment-protein complexes (Lepetit *et al*., 2010; Petroutsos *et al*., 2014; Wang *et al*., 2019; Nagao *et al*., 2019; Pi *et al*., 2019; Volpe & Büchel, 2024). Extraplastidal membranes contain mainly phosphatidylcholine (PC), phosphatidylethanolamine (PE), betaine lipids and host the elongation and desaturation machinery leading to very-long-chain polyunsaturated FA (VLC-PUFA) such as eicosapentaenoic acid (EPA, 20:5) and docosahexaenoic acid (DHA, 22:6) (Sérès *et al*., 2026). These ω3 FA are of major nutritional importance in polar trophic networks (Baird, 2022; Amiraux *et al*., 2021; Duerksen *et al*., 2014; Schmidt *et al*., 2024).

**Fig. 1.**
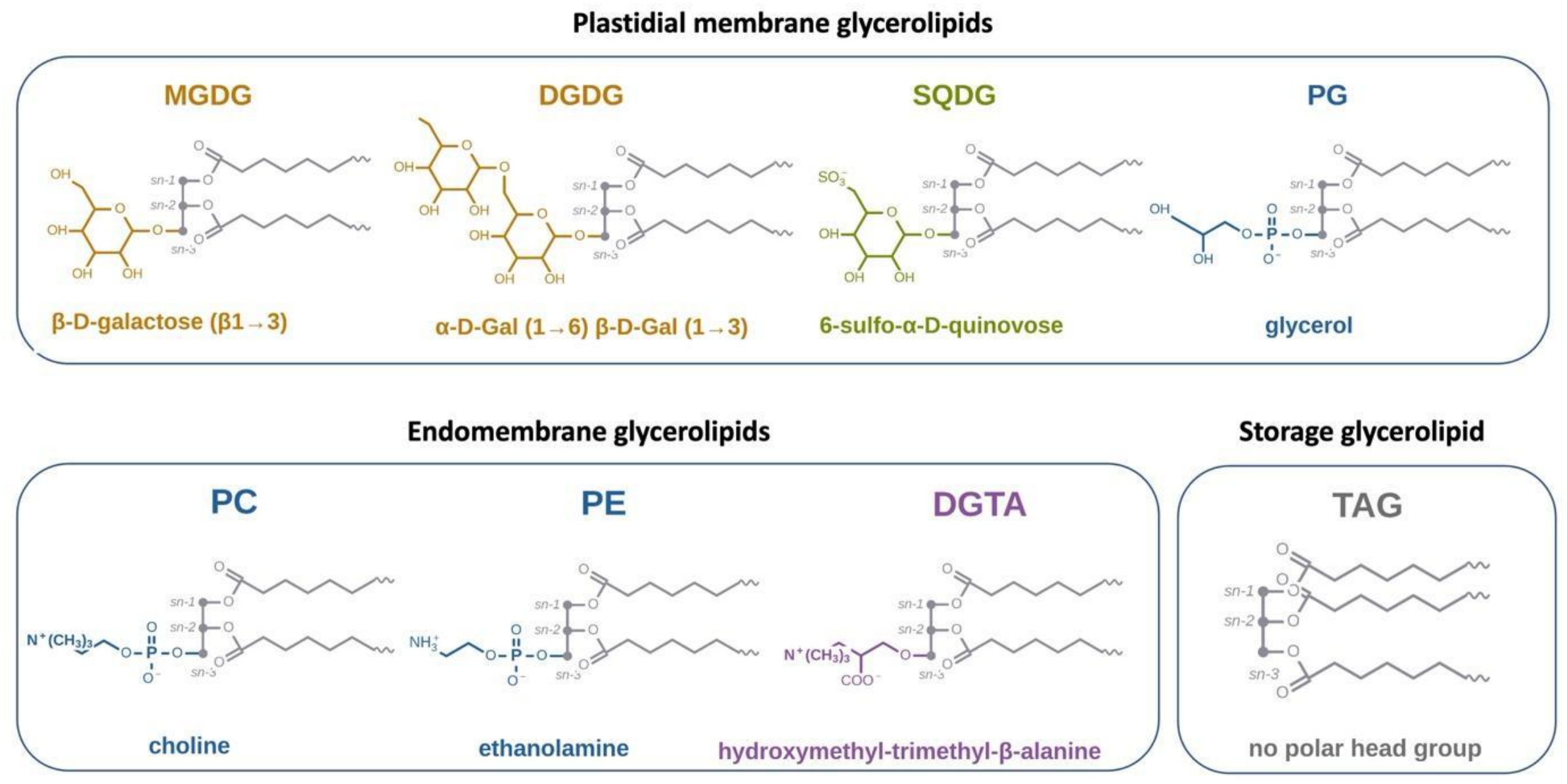
Diatom major glycerolipid classes. Schematised structures of the four plastid lipids (MGDG, DGDG, SQDG, PG), the three major lipids of the endomembrane system (PC, PE, DGTA) and the storage lipid triacylglycerol (TAG). The polar head groups define the lipid classes. The nature of the fatty acids at positions sn-1, sn-2 and sn-3 defines the molecular species for each class. DGDG, digalactosyldiacylglycerol; DGTA, diacylglyceryl hydroxymethyltrimethyl-β-alanine; MGDG, monogalactosyldiacylglycerol; PC, phosphatidylcholine; PE, phosphatidylethanolamine; PG, phosphatidylglycerol; SQDG, sulfoquinovosyldiacylglycerol; TAG, triacylglycerol.

The length and unsaturation of FA are major determinants of membrane fluidity, and their adjustment to low temperature context is a key component of homeoviscous adaptation in the cell and at the ocean global scale (Holm *et al*., 2022; Morgan-Kiss *et al*., 2006; Wada & Murata, 2007). In polar diatoms, the proportion of PUFA (in particular 16:4 and 20:5) increases at low temperature, unlike polar green algae and dinoflagellates, which contain mainly C18 PUFA (Teoh *et al*., 2004, 2013). For example, in the West Greenland, spring blooms dominated by *Thalassiosira* and *Chaetoceros* are likewise rich in 16:1 and 20:5, often considered as markers of diatoms (Reuss & Poulsen, 2002). In *Phaeodactylum tricornutum*, the low-temperature remodelling of chloroplast glycerolipids is itself light-dependent, showing that light and temperature responses can converge at the level of membrane lipids (Sérès *et al*., 2025). In polar diatoms, light limitation was shown to remodel chloroplast lipids: three co-occurring species grown at -1 °C under 15 and 2 µmol photons m^-2^ s^-1^ increased the 20:5 associated with MGDG by about half at the lower irradiance and raised the MGDG to DGDG ratio from 3.4 to 5.7 (Mock & Kroon, 2002a,b). In diatom-dominated ice-algal communities of the Barents Sea, the glycolipid fraction is rich in 20:5 and C16 PUFA, in particular 16:4, with no clear difference between spring and autumn samples, which were collected under similar irradiance (Henderson *et al*., 1998). When light intensity beneath the ice increases and communities are dominated by diatoms, the mass % of PUFAs (20:5 and ƩC16 PUFAs) decreases as light intensity increases (Leu *et al*., 2010, 2026). However, how specific glycerolipid classes and their acyl chains are remodelled in response to decreasing irradiance remains unresolved yet.

The required framework to address these questions is available in *P. tricornutum*. In this pennate, PUFAs are produced by two systems operating in separate compartments and with distinct lipid carriers (Dolch & Maréchal, 2015). Within the chloroplast, the first desaturation acts on the 16:0 acid bound to an acyl carrier protein (Smith *et al*., 2021) and then, sequential desaturations are performed on the esterified C16 chain to a glycerolipid which terminates with the 16:4 acid. In the endomembrane system, successive elongations and desaturations provide the extension of C18 chains to 20:5 and 22:6, a process associated with a platform lipid from which the terminal chains are released (Dolch *et al*., 2017; Sérès *et al*., 2026). The reference glycerolipidomic profile of *P. tricornutum* and its modulation under nutrient starvation, cold and darkness are established (Abida *et al*., 2015; Guéguen *et al*., 2024; Sérès *et al*., 2026), however, no comparable description under the same analytical framework exists for polar diatoms and for the centric lineage.

We address two questions in this study. First, we determine which molecular signatures distinguish the glycerolipidomes of polar pennate and centric diatoms (*F. cylindrus*, *C. neogracile*, *C. gelidus* and *T. gravida*) from the temperate model *P. tricornutum*, resolving acyl-chain length, unsaturation, pairing and lipid support rather than bulk FA composition. Second, we determine how declining irradiance impacts this architecture over the range from 10 to 0.3 µmol photons m^-2^ s^-1^, the lower value close to the growth compensation point of *F. cylindrus*.

## Methods

### Strains and culture conditions

*Fragilariopsis cylindrus* CCMP3323, *Chaetoceros neogracile* RCC5317, *Chaetoceros gelidus* RCC5266 and *Thalassiosira gravida* CCMP986 were used. Cultures were grown in prefiltered Baffin Bay seawater enriched with f/2 medium, at 0 ± 1 °C under continuous illumination provided by LightTape^®^ (Richmond, USA) in cylindrical glass vessels. For the light-decline experiment, cultures were acclimated successively to 10, 3, 1 and 0.3 µmol photons m^-2^ s^-1^; each irradiance was held for at least 21 days and cultures were maintained in exponential phase (∼10^6^ cells mL^-1^) by semi-continuous dilution to avoid any self-shading effects, in three biological replicates per irradiance. To provide the biomass required for the characterisation of the reference glycerolipidomes, the four polar diatoms were harvested separately in exponential phase at 10 µmol photons m^-2^ s^-1^ in 8 L tanks. Values for *P. tricornutum* are those of Abida *et al*. (2015), obtained at 40 µmol photons m^-2^ s^-1^ and 20 °C, with molecular species proportions corrected using the six replicates of Guéguen *et al*. (2024).

### Lipid extraction and total fatty acid content

For each sample, approximately 10^10^ cells were harvested by centrifugation, immediately frozen in liquid nitrogen and dried under vacuum. Glycerolipids were extracted as described previously (Simionato *et al*., 2013; Abida *et al*., 2015; Jouhet *et al*., 2017) and the purified lipids were dissolved in pure chloroform. An aliquot of each extract was subjected to methanolysis and the resulting FA methyl esters were identified and quantified by gas chromatography coupled to flame ionisation detection (GC-FID), giving the total FA content of each extract, used for normalisation of LC-MS/MS injections. In *C. neogracile* and *C. gelidus*, the total fatty acids of the 0.3 µmol photons m^-2^ s^-1^ cultures contained branched and odd-chain fatty acids of bacterial origin and were not used to compare EPA proportions.

### Glycerolipid class separation and molecular species identification

*F. cylindrus* was first characterised by the procedure used for *P. tricornutum* (Abida *et al*., 2015). Lipid classes were separated by thin-layer chromatography (TLC) on glass-backed silica gel plates (Merck) using two systems (See **Supplementary Methods** for the TLC/MS^2^ protocol details). Molecular species were identified by MS^2^ analysis of their precursor ions or by neutral-loss analysis, and the positions of the acyl chains on the glycerol backbone were deduced from the asymmetric abundance of the collision fragments (Abida *et al*., 2015). The class composition and molecular species assignments obtained by this route were confirmed by LC-MS/MS on the same extract, under the conditions given below; the consistency of the two approaches has been established previously on microalgal and plant material (Jouhet *et al*., 2017). The *F. cylindrus* and *P. tricornutum* profiles obtained in this way were combined into a reference annotation of molecular species, which was then applied to the three other species and completed by the MS^2^ analysis of a mixed sample of these three species (**Table S1**).

### Glycerolipid LC-MS/MS analyses

Glycerolipid classes and their molecular species were quantified by LC-MS/MS in all five species. For *F. cylindrus*, the LC-MS/MS analysis was calibrated with a *P. tricornutum* and *Nannochloropsis* gaditana mixed extract used as quantified control (QC) (Jouhet *et al*., 2017). *C. neogracile*, *C. gelidus* and *T. gravida* were analysed directly by LC-MS/MS, without prior chromatographic separation of the classes. Lipid extracts corresponding to 25 nmol of total fatty acids were dissolved in 100 µL of chloroform:methanol (2:1, v/v) containing 125 pmol of each internal standard. Lipids were separated on an Agilent 1200 HPLC system fitted with a 150 mm × 3 mm × 5 µm diol column (Macherey-Nagel) at 40 °C and quantified by MS/MS on an Agilent 6460 triple quadrupole mass spectrometer equipped with a jet-stream electrospray ion source, as described previously (Jouhet *et al*., 2017). Quantification was performed by multiple reaction monitoring of all molecular species listed in **Table S1**. Spectra were processed with the Agilent MassHunter Workstation software, and lipid amounts were corrected for response differences between internal standards and endogenous lipids and by comparison with the QC, thanks to an in-house software developed by the LIPANG platform. The relative proportion of each lipid class was determined as described previously (Jouhet *et al*., 2017).

### Molecular species annotation and reporting

Molecular species were designated by a notation adapted from Guéguen *et al*. (2024). At the species level, the total number of FA carbons and the total number of double bonds are given, separated by a colon (*e.g.* MGDG 36:7). At the molecular species level, the individual FA chains are specified: a hyphen indicates that the chain composition is established but not the positions on the glycerol backbone (*e.g.* 20:5-16:2), whereas a slash indicates that the *sn* positions have been determined, in the order *sn*-1/*sn*-2 (*e.g*. 20:5/16:0); TAG bear three FA and are annotated accordingly (*e.g.,* 20:5/16:0/16:1), the *sn*-1 and *sn*-3 positions being indistinguishable (See **Supplementary Methods** for species annotation details). In **Table S1**, Lipid classes and molecular species are reported when they reach 2 % of the relevant total in the reference lipidomes. In the text, **Tables 1 and 2 and Fig. 3**, proportions of molecular species in the reference lipidomes are expressed relative to the sum of the species retained in **Table S1**, which account for 71-100 % of each class; **Fig. 2** gives mol % of the class as measured. The unsaturation index (*ui*) of a class is the mean number of double bonds per acyl chain, *ui* = Σ (p_i_ × d_i_)/*n*, where p_i_ is the proportion of molecular species i, d_i_ its total number of double bonds and *n* the number of acyl chains per molecule; mean acyl-chain length was calculated in the same way from the total number of carbons. Derived quantities cited in the text are given in **Table S3**. In the light-decline experiment, lyso species were removed and diacyl species renormalized to 100 % of the class before analysis at the molecular-species level, whereas class abundances are those measured, except in *C. neogracile* and *C. gelidus*, where PE was excluded and the other classes renormalised to 100 % (see Supplementary Methods).

**Fig. 2.**
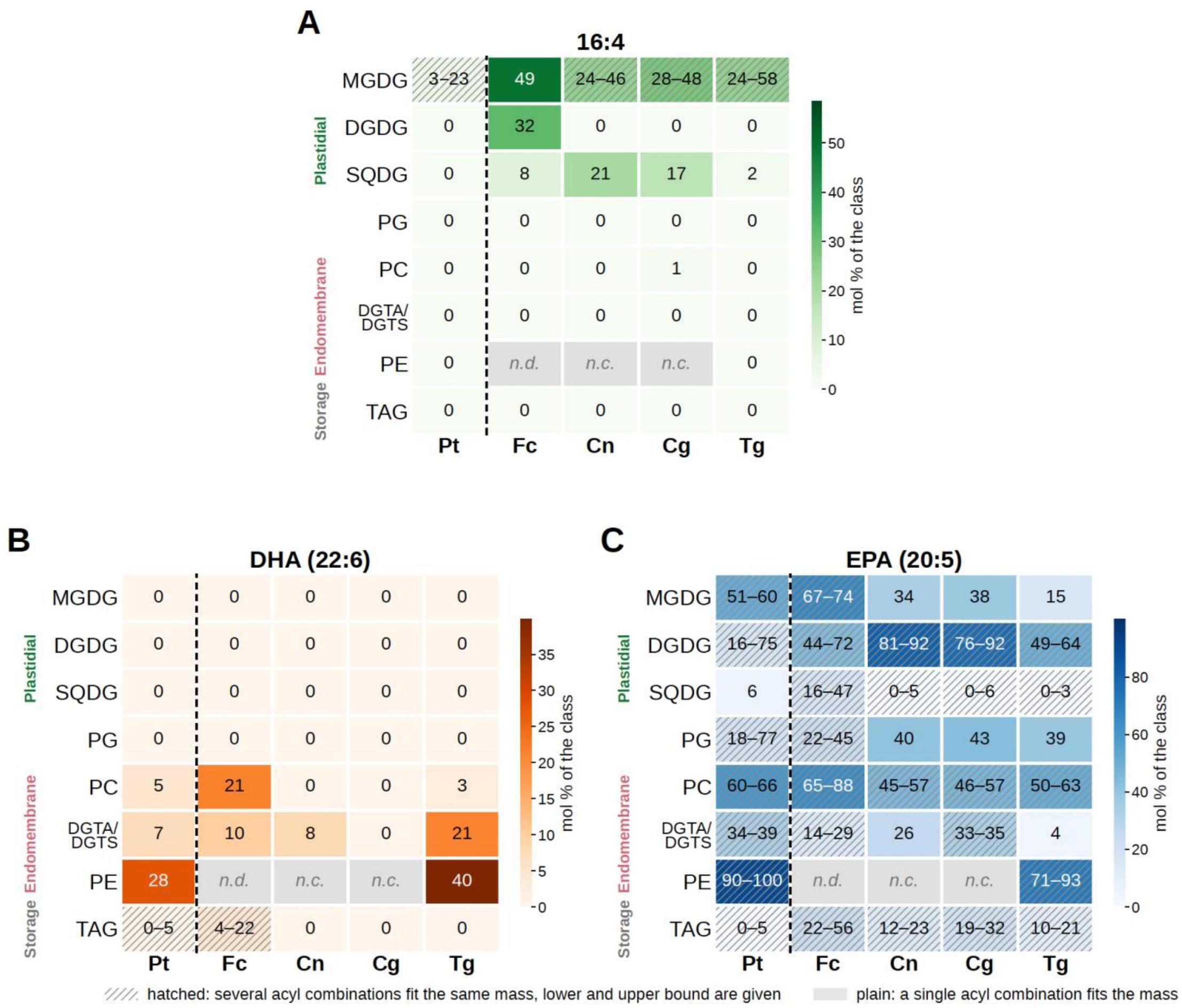
Comparison of the distribution of PUFA signatures across lipid classes across temperate model and polar diatoms. **A** for 16:4, **B** for 22:6 DHA and **C** for 20:5, EPA. Each cell gives the proportion of a lipid class carrying at least one chain of the indicated fatty acid, expressed as mol % of that class (color scale). Lipid classes are grouped as plastidal (MGDG, DGDG, SQDG, PG), endomembrane (PC, DGTA, PE) and storage (TAG) lipids. Species are *P. tricornutum* (Pt), *F. cylindrus* (Fc), *C. neogracile* (Cn), *C. gelidus* (Cg) and *T. gravida* (Tg). The dashed line separates the temperate from the polar diatoms. Values for P. tricornutum are those of Guéguen *et al*. (2024), wild type, n = 6. Molecular species are identified by their total carbon and double-bond number, so one mass may correspond to multiple acyl combinations. When only one combination is possible, a single value is shown (**Table S1** and methods). When several are, hatched cells show a minimum and a maximum. Grey cells indicate a lipid class that was not detected (n.d.) or not considered (n.c., i.e. PE of *C. neogracile* and *C. gelidus*, see Method).

**Fig. 3.**
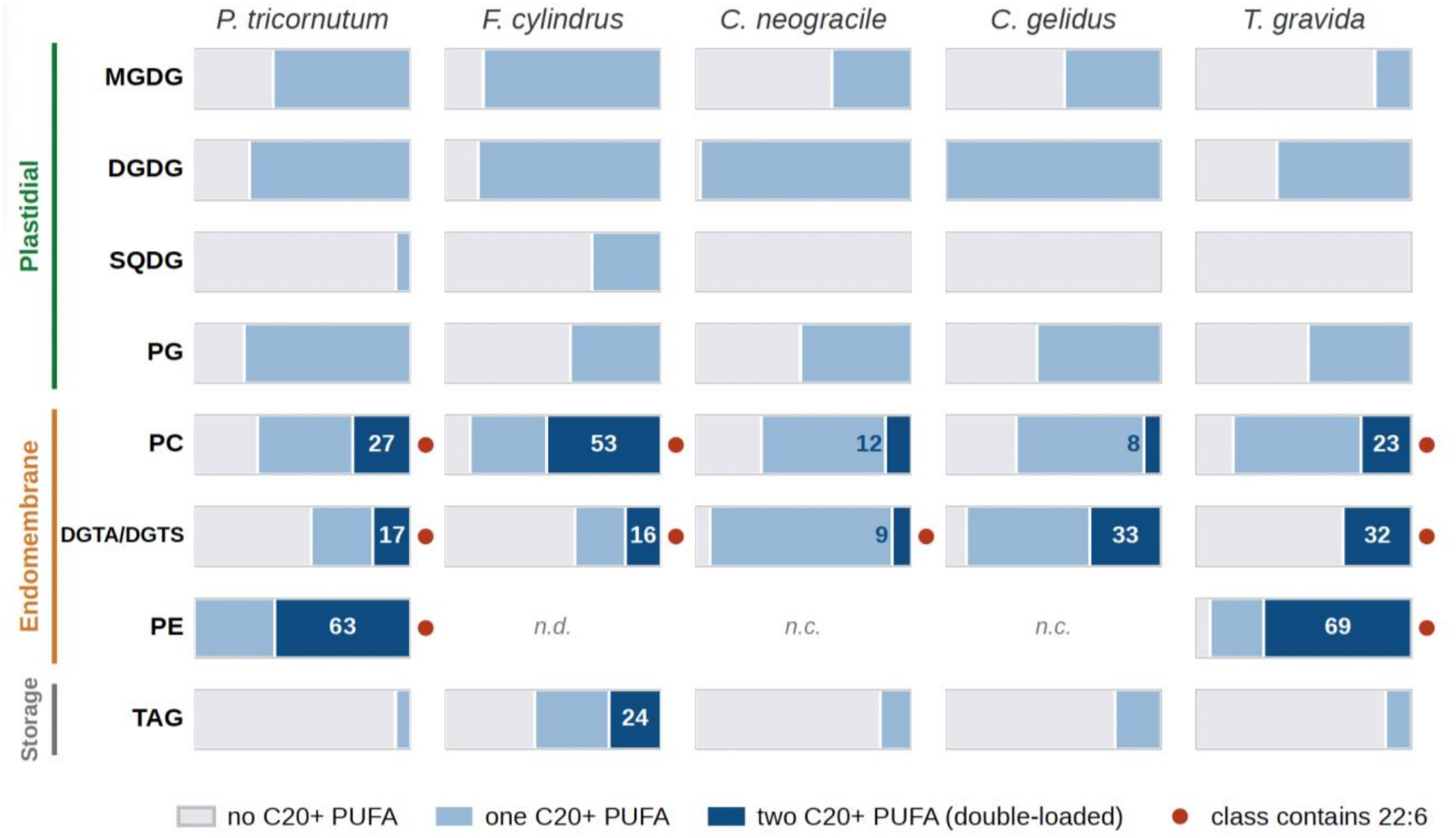
Number of C20+ polyunsaturated chains carried per glycerolipid molecule in temperate model and polar diatoms. Bars give the composition of the class in mol % of its molecular species in each lipid class, split according to how many chains of 20 carbons or more bearing at least three double bonds are esterified to the same glycerol backbone. The three categories are mutually exclusive and sum to 100 %. Numbers within or next to the dark segment give the proportion of molecular species carrying two such chains, in mol % of the class. Dots mark classes in which 22:6 was detected. n.d., not detected; n.c., not considered (PE of *C. neogracile* and *C. gelidus*, see Methods). Because TAG carries three acyl positions rather than two, its dark segment corresponds to two or more C20+ chains and is not directly comparable with that of the diacyl classes.

**Table 1.** Unsaturation index (*ui,* double bonds per acyl chain). The *ui* values were calculated from **Table S1**. DGTA/DGTS, betaine lipid: DGTA in *P. tricornutum*, not resolved between the isobaric DGTA and DGTS in the polar diatoms. n.c., not considered: PE of *C. neogracile* and *C. gelidus* (see Methods).

|  |  | **Pennate diatom** |  | **Centric diatoms** |  |  |
|  |  | Temperate model | Polar diatoms |  |  |  |
|  | Lipid class | ***P. tricornutum*** | ***F. cylindrus*** | ***C. neogracile*** | ***C. gelidus*** | ***T. gravida*** |
|---|---|---|---|---|---|---|
| Plastidal | MGDG | 3.30 | 3.67 | 2.99 | 3.26 | 2.84 |
|  | DGDG | 2.66 | **3.47** | **3.49** | **3.48** | **3.18** |
|  | SQDG | 0.58 | **2.21** | **1.29** | **1.18** | **0.98** |
|  | PG | **2.34** | 1.66 | 1.63 | 1.71 | 1.53 |
| Endomembrane system | PC | 3.13 | 3.95 | 2.92 | 2.81 | 3.62 |
|  | DGTA/DGTS | 2.18 | 2.26 | 3.16 | 3.04 | 2.31 |
|  | PE | 4.58 | n.d. | n.c. | n.c. | 4.45 |
| Storage | TAG | 0.72 | **2.31** | **1.14** | **1.31** | **1.13** |

**Table 2.** MGDG composition (mol % of the annotated molecular species of the class, Table S1). Assignment of the upper block is based on total carbon and total double-bond number, both determined by mass and therefore independent of chain-partitioning ambiguity. The lower block is a cross-section of the same class, listing the individually annotated species that contain 16:4; their sum is a lower bound.

|  | **Pennate diatoms** |  | **Centric diatoms** |  |  |
|  | Temperate model | Polar diatoms |  |  |  |
|  | ***P. tricornutum*** | ***F. cylindrus*** | ***C. neogracile*** | ***C. gelidus*** | ***T. gravida*** |
|---|---|---|---|---|---|
| **Composition** |  |  |  |  |  |
| Two C16 chains, ≤5 double bonds | 31 | 18 | 45 | 36 | 46 |
| Two C16 chains, ≥6 double bonds | 5 | 0 | 18 | 19 | 37 |
| Contains a C20 chain | **64** | **82** | 37 | 45 | 17 |
| **Of which 16:4-containing** |  |  |  |  |  |
| 30:4 (14:0/16:4) | 0 | 0 | 0 | 2 | 0 |
| 32:7 (16:3/16:4) | 0 | 0 | 4 | 4 | 16 |
| 32:8 (16:4/16:4) | 0 | 0 | 3 | 3 | 0 |
| 36:9 (20:5/16:4) | 3 | 55 | 20 | 24 | 11 |
| **total 16:4-bearing** | **3** | **55** | **27** | **33** | **27** |

### Identification of F. cylindrus genes of glycerolipid and PUFA metabolism

Homologues of the enzymes of the *P. tricornutum* pathway (plastidal GPAT and LPAAT, MGDG synthases, plastidal and endomembrane desaturases and elongases) were searched in the annotated proteome of *F. cylindrus* (Mock *et al*., 2017) by BLASTp (E-value threshold 0.05) followed by manual curation; the best hit of each query is reported in **Table S3** with its alignment score and percentage of identity. For the MGDG synthases, the three *P. tricornutum* isoforms MGDα, MGDβ and MGDγ (Guéguen *et al*., 2024) were used as queries, and the two homologues recovered were placed by phylogenetic analysis with respect to the three *P. tricornutum* branches. Candidate plastidal desaturases were named after their closest *P. tricornutum* homologue: PlastidΔ12FAD (FAD6; FRACYDRAFT_178606), PlastidΔ6FAD (FRACYDRAFT_207039) and PlastidΔ15FAD (FRACYDRAFT_138896). Expression values are those of the darkness treatment of Mock et al. (2017).

### Statistical analysis

Each variable was compared among the four irradiances by one-way ANOVA, followed by Dunnett’s test of each irradiance against 10 µmol photons m^-2^ s^-1^ and, unless stated otherwise, the *p* values given in the text are those of Dunnett’s test between 10 and 0.3 µmol photons m^-2^ s^-1^. In **Figs S1-S5**, each of the three lower irradiances was compared with 10 µmol photons m^-2^ s^-1^ by the same test, with Benjamini-Hochberg correction applied, and the false discovery rate *q* is reported. In **Figs 4 and 5**, the overall trend of each variable was described by a least-squares regression of the replicate values against log_10_ irradiance; the line is drawn thick when the slope differs from zero at *p* < 0.05. Because this regression assumes a response proportional to log irradiance, a lack-of-fit test comparing it with the ANOVA model was used to identify responses that depart from it, such as a step between two irradiances. In *C. neogracile* and *C. gelidus*, samples were processed in two batches, one comprising the 3 and 1 µmol photons m^-2^ s^-1^ cultures and the other the 10 and 0.3 µmol photons m^-2^ s^-1^ cultures; comparing the two ends therefore compares conditions handled together, and a batch effect cannot generate a difference between them. All statistics related to the various tests are presented in **Table S2.** Analyses and figures were produced in Python 3.13.16 with numpy 2.5.3, pandas 3.0.5, scipy 1.18.1, matplotlib 3.11.2 and openpyxl 3.1.5, from the Source Data files.

**Fig. 4.**
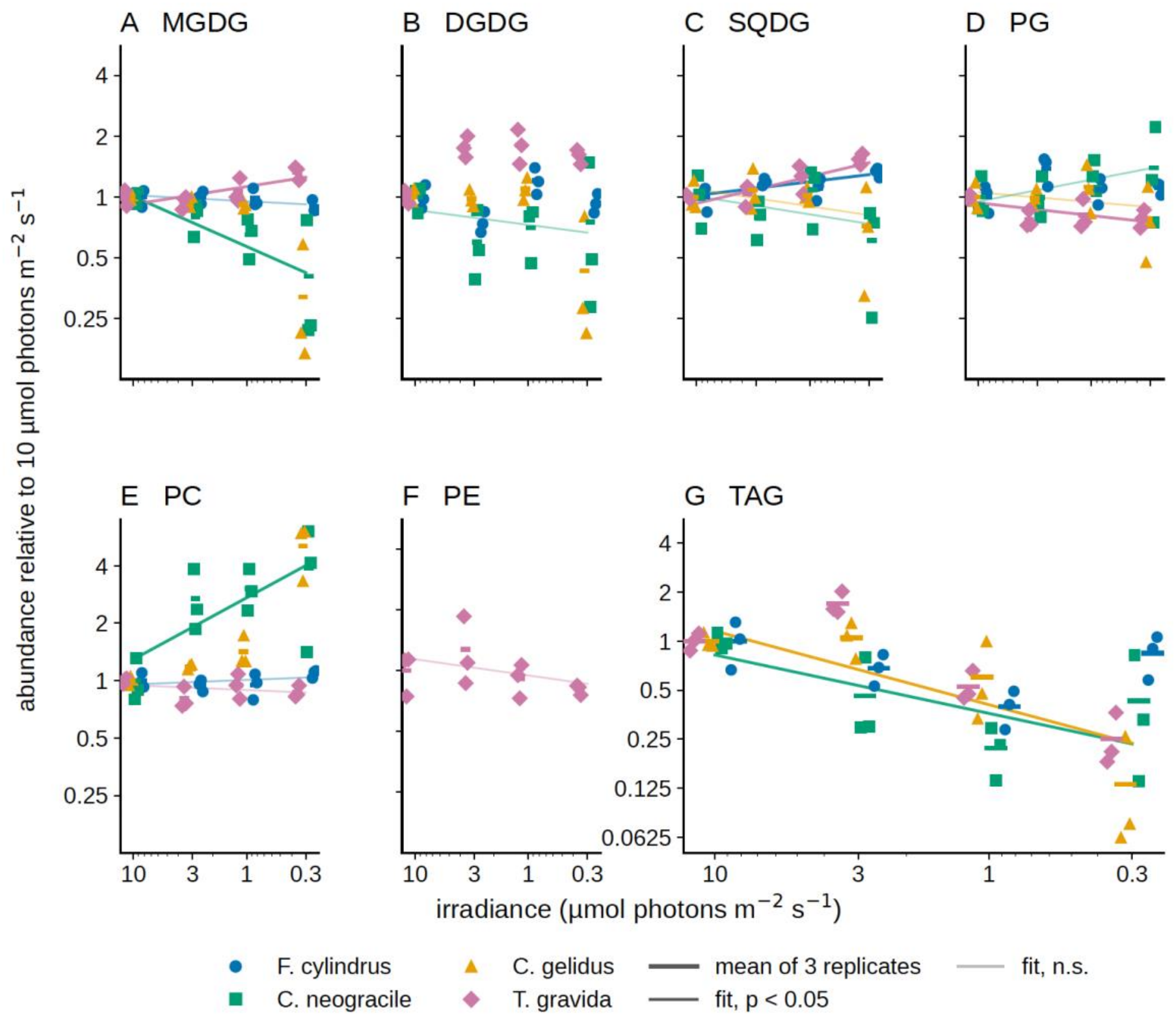
Relative change in glycerolipid classes from 10 to 0.3 µmol photons m^-2^ s^-1^ in polar diatoms. **A-G**, each class is expressed relative to its mean at 10 µmol photons m^-2^ s^-1^ (value = 1) mol % of total glycerolipids, as in **Table S2.** Mean abundances at 10 µmol photons m^-2^ s^-1^, for *F. cylindrus*, *C. neogracile*, *C. gelidus* and *T. gravida*, are indicated in **Table C** of lipid classes in the LC-MS/MS **data sources** for each species. PE was not detected in F. cylindrus and was not considered in the two Chaetoceros species. Symbols show the three biological replicates and dash their means. Lines are least-squares fits against log_10_ irradiance, thick for slopes with p < 0.05 and thin otherwise. No line is shown when the lack-of-fit test is significant (*p* < 0.05), which indicates a response that is not linear in log irradiance, such as a step between two irradiances and all statistics are in **Table S2**.

**Fig. 5.**
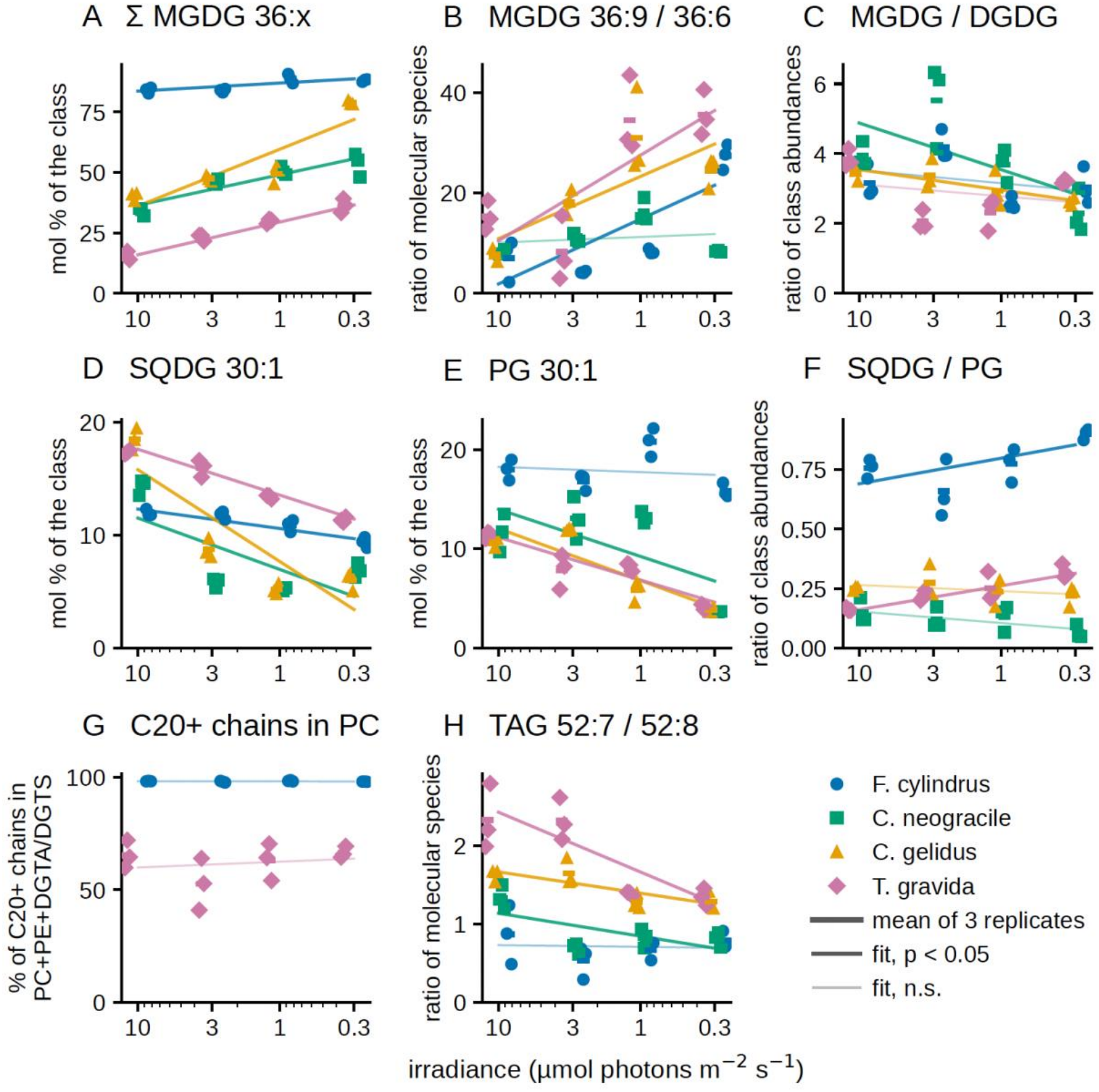
Eight glycerolipid variables followed from 10 to 0.3 µmol photons m^-2^ s^-1^ in four polar diatoms. **A**, summed MGDG species pairing a C16 chain with 20:5, as mol % of the class. **B**, MGDG 36:9 (20:5/16:4)/36:6 (20:5/16:1), reporting C16 desaturation at constant chain length. **C**, MGDG/DGDG. **D, E**, SQDG and PG 30:1 (14:0/16:1), as mol % of each class. **F**, SQDG/PG. **G**, fraction of C20+ PUFA chains across the three platform lipids carried by PC in F. cylindrus and T. gravida. In the two Chaetoceros species, PE was not considered (see Methods), and PC carries more than 99 % of the C20+ chains at all irradiances. This ratio is based on acyl chains, not class abundances. C20+ PUFA are chains ≥20 carbons with at least three double bonds, counted from the assignments in **Table S1** and weighted by class abundance. **H**, TAG 52:7 (20:5-16:1-16:1)/52:8 (20:5-16:1-16:2), reporting C16 desaturation in TAG. Symbols show the three biological replicates and dash their means. Lines are least-squares fits against log_10_ irradiance, thick when the slope differs from zero at *p* < 0.05 and thin otherwise. Irradiance is shown on a reversed logarithmic scale. Statistics are in **Table S2**.

## Results

### Part I: distinguishing polar vs. temperate glycerolipidomes

#### Structural characterisation and annotation of glycerolipids in polar diatoms compared with P. tricornutum

The glycerolipidomes of one pennate (*F. cylindrus* CCMP3323) and three centric (*C. neogracile* RCC5317, *C. gelidus* RCC5266 and *T. gravida* CCMP986) polar diatoms were characterised and compared with the reference glycerolipidome of the temperate model *P. tricornutum* (Abida *et al*., 2015; Guéguen *et al*., 2024). We quantified the four thylakoid lipids (MGDG, DGDG, SQDG, PG), the three major lipids of the endomembrane system (PC, PE and the betaine lipid, DGTA (diacylglycerylhydroxymethyl-N,N,N-trimethyl-β-alanine) in *P. tricornutum* and DGTA/DGTS (DGTA or the isobaric DGTS, diacylglyceryl-N,N,N-trimethylhomoserine, which LC-MS/MS does not distinguish) in the polar diatoms) and the storage triacylglycerols (TAG). All eight classes were detected in the four polar diatoms except PE, which was below detection threshold in *F. cylindrus*. In the two *Chaetoceros* species, PE was dominated by 32:1 and 32:2 (16:0/16:1 and 16:1/16:1), a profile typical of bacteria rather than of diatoms, and was not considered further for these two species (see methods).

#### Plastidal C16 desaturation and endomembrane PUFA synthesis remain compartmentalised across diatoms

In *P. tricornutum*, 16:4 is a signature of plastidial C16 desaturation, which proceeds *in situ* on glycerolipids, whereas C20 and C22 PUFAs are synthesised via elongation and desaturation on extraplastidal platform lipids. Three observations suggest that this spatial organisation is conserved in all polar diatoms. First, 16:4 was essentially restricted to plastid glycolipids (**Fig. 2A**), abundant in MGDG, present in SQDG across all polar diatoms and in *F. cylindrus* DGDG, while it was absent from PG and negligible (≤ 1%) in extraplastidial lipids (PC, PE, DGTA/DGTS). Second, DHA (22:6) exhibited reciprocal compartmentalisation (**Fig. 2B**), being completely absent from plastid lipids across all five species, but present in the extraplastidial classes (PC, DGTA/DGTS, PE and TAG in *F. cylindrus*). By contrast, EPA (20:5) occurred in both plastidal and extraplastidal lipids (**Fig. 2C**), coherent with its synthesis in the endomembrane system and its subsequent import into the chloroplast. Third, species with two C20+ PUFA chains were absent from plastidial lipids but accounted for 8-53% of PC, 9-33% of DGTA/DGTS and 63-69% of PE in *P. tricornutum* and *T. gravida* (**Fig. 3**). These double-chain C20+ species were restricted to specific pairs (20:3-20:4, 20:4-20:5, 20:4-22:6 and 20:5-22:6), consistent with the sequential process of elongation and desaturation on the endomembrane platforms.

#### Higher unsaturation of polar diatom DGDG and SQDG and F. cylindrus TAG

The *unsaturation index* (*ui*, mean number of double bonds per acyl chain) was higher in all polar diatoms than in *P. tricornutum* for two plastidial glycerolipids: DGDG (3.18-3.49 vs. 2.66) and SQDG (0.98-2.21 vs. 0.58) (**Table 1**). In the three polar centrics, SQDG acyl chains were also shorter (mean length of 15.1-15.2 carbons versus 16.6 in *P. tricornutum* and 17.7 in *F. cylindrus*; **Table S3**), driven by the abundant 28:0 and 30:x (30:2 to 30:4) species pairing 14:0 with more desaturated C16 chains (**Table S1**). Conversely, PG was the only plastidial class less unsaturated in polar diatoms (*ui* = 1.53-1.71 vs. 2.34), reflecting the replacement of 16:1 by 16:0 alongside 20:5-containing species (**Table S1**). Meanwhile, MGDG *ui* showed no comparable separation with a common range of 2.84-3.67, indicating that MGDG differences lie in molecular-species composition rather than mean unsaturation. *F. cylindrus* distinguished from the other lipidomes by a highly unsaturated TAG (*ui* of 2.31 vs. 0.72-1.31 in the other species), with 24% of its TAG species carrying two C20+ chains, a configuration not detected in the TAG of the other four lipidomes (**Fig. 3**), making its storage pool much richer in PUFA than those of the other diatoms.

#### Enrichment in 20:5/16:4 of polar diatoms MGDG, extending to DGDG and SQDG for F. cylindrus

Compared to *P. tricornutum*, all polar diatoms exhibited an enrichment of 16:4 in MGDG species (27-55% vs. 3%; **Table 2**). Among the MGDG species containing a C20 chain, 36:9 (20:5/16:4) accounted for 53-66% in the four polar diatoms, compared with only 5% in *P. tricornutum* (**Table S3**), where 36:8 (20:5/16:3) predominates (**Table S1**), indicating that the plastidial desaturation stops one step earlier in the temperate model. The molecular species carrying 16:4 nevertheless differed between diatom lineages. While molecular species containing a C20 chain predominated in MGDG in the pennate diatoms *P. tricornutum* and *F. cylindrus* (64% and 82% respectively, **Table 2**), they accounted for only 17 to 45% in the three centric diatoms. In the centrics, 16:4 was instead paired with C16 or C14 chains, in 32:7 (16:3/16:4), 32:8 (16:4/16:4) and, in *C. gelidus*, 30:4 (14:0/16:4), configurations not detected in the pennate species (**Table 2**). The plastidial desaturation of C16 chains also differed among glycolipid classes: whereas 36:7 (20:5/16:2) predominated in DGDG in four of the five lipidomes (44-70%), *F. cylindrus* was the only species to accumulate 36:9 in both DGDG (38%) and SQDG (10%), extending the terminal 20:5/16:4 configuration beyond MGDG.

#### VLC-PUFA biosynthetic platform lipids vary among species without a common polar-diatom pattern

Outside the plastid, the *ui* of VLC-PUFA platform lipids (PC, PE, and DGTA/DGTS) varied across species without any common polar trend (**Table 1**). PC ranged from 2.81 to 3.95, DGTA/DGTS from 2.18 to 3.16, and PE (detected only in *P. tricornutum* and *T. gravida)* reached the highest values of 4.58 and 4.45, respectively. Among these three classes, PC showed the most conserved C20+ loading, with 67-88% of its species carrying at least one C20+ PUFA across the five lipidomes (**Fig. 3**). PE was the most enriched in VLC-PUFA, with 63% and 69% of its species carrying two C20+ chains in *P. tricornutum* and *T. gravida*, whereas its absence in *F. cylindrus* leaves PC as the primary extraplastidial platform (**Fig. 3**). Similarly, DHA (22:6) abundance and its partitioning among these extraplastidial classes did not define a polar signature (**Fig. 2B**). In the two *Chaetoceros*, DHA was not detected (*C. gelidus*) or minor (≤ 8% of DGTA/DGTS in *C. neogracile*), whereas in the centric *T. gravida* it accumulated in PE (40%) and DGTA/DGTS (21%). Between the two pennates, DHA partitioned mainly into PE in *P. tricornutum* (28% of PE vs. 5% of PC), but into PC in *F. cylindrus* (21%), consistent with its lack of PE. Overall, rather than being representative of the polar diatoms, *F. cylindrus* stood apart from the three centric species through its lack of PE, the highest ui in MGDG, SQDG, PC and TAG, TAG species carrying two C20+ chains, and the extension of 20:5/16:4 to DGDG and SQDG.

### Part II: Response of polar glycerolipidomes to light scarcity

The polar diatoms were acclimated during 21 days at 10, 3, 1 and 0.3 µmol photons m^-2^ s^-1^ (0 ± 1 °C) in three biological replicates (**Figs 4 and 5; Figs S1-S5**). Between 136 and 166 molecular species were quantified per diatom (>600 in total) and each variation was compared among the four irradiances by one-way ANOVA followed by Dunnett’s test against 10 µmol photons m^-2^ s^-1^. Unless specified, *p*-values correspond to the Dunnett test comparing 0.3 to 10 µmol of photons m^-2^ s^-1^ conditions. The overall trend was described by least-squares regression against log_10_ irradiance, and non-linear responses with a lack-of-fit test.

#### Glycerolipid class remodelling across the irradiance gradient in the polar diatoms

Over the light range, lipid class distribution followed two different trends between species (**Fig. 4 & Table S2**). In *F. cylindrus* and *T. gravida*, plastidial glycolipids were maintained or enriched as light declined, leading to an increase in SQDG content in both species (from 8.5 to 11.3 % of total glycolipids, *p* = 0.015, and from 1.6 to 2.5%, *p* = 0.002, respectively). In *T. gravid*a, this increase was accompanied by a greater rise in MGDG content (from 25.4 to 33.7%, *p* = 0.015). By contrast, both *Chaetoceros* species exhibited a marked shift from MGDG to PC under low-light conditions. In *C. neogracile*, the MGDG proportion decreased gradually from 52.9 to 21.5% (*p* = 0.013) while PC increased from 12.1 to 47.0% (*p* = 0.019). In *C. gelidus*, the proportions by class remained stable down to 1 μmol photons m^-2^ s^-1^ before abruptly shifting at 0.3 μmol photons m^-2^ s^-1^ (MGDG shifted from 49.7 to 15.9% and PC from 12.7 to 64.3%, *p* < 0.001; lack of fit *p* ≤ 0.01). Since *Chaetoceros* species showed an increased contribution of bacterial lipids at 0.3 μmol photons m^-2^ s^-1^ (see Methods), their proportions by class at this lowest irradiance level should be interpreted with caution.

In all four species, the light intensity reduction did not induce any nutrient starvation signature nor any disruption in PUFA compartmentalisation. TAG remained below 11% of total glycerolipids and declined rather than increased under low-light conditions in the three centric species (**Fig. 4G**) and betaine-based lipids did not replace PC (DGTA/DGTS:PC < 0.04; **Fig. S1**). Similarly, amongst the 259 plastidial molecular species monitored (**Fig. S2 and S3**), none contained 22:6 or two C20+ chain pairs, while 16:4 remained almost entirely absent from PC, PE and DGTA/DGTS (except for 1.3-1.5% PC 36:9 at 10 μmol photons m^-2^ s^-1^ in the centrics; **Fig. S4**). The strict plastid-endomembrane compartmentation therefore persisted across the whole light range studied here.

#### Declining irradiance enriches MGDG in EPA and hyper-unsaturated acyl chains

Despite differences in MGDG class abundance (**Fig. 4A**), three characteristics of MGDG remodelling were common across all four diatoms (**Fig. S2**). First, the mean acyl chain length (*p* ≤ 0.007) and the unsaturation degree (*p* ≤ 0.024) increased in each diatom, reflecting a shift from C16/C16 (32:x) towards C20/C16 (36:x) species (**Fig. 5A**). As 32:x decreased, the 36:x pool increased from 84.0 to 88.1% of MGDG in *F. cylindrus*, from 33.9 to 53.6% in *C. neogracile*, from 40.2 to 78.8% in *C. gelidus* and from 15.7 to 36.3% in *T. gravida*. Second, within the 36:x pool expansion, 36:9 (20:5/16:4) specifically was the only MGDG molecular species to increase significantly in the three centric diatoms: *C. neogracile* (from 18.0 to 29.4%), *C. gelidus* (from 20.3 to 53.5%) and *T. gravida* (from 9.6 to 20.9%; all *p* < 0.001), and trended to increase in *F. cylindrus* (from 40.8 to 56.0%, *p* = 0.15). Finally, the 32:4 proportion decreased in all species (*p* ≤ 0.006), as well as the 32:3 and 32:5 proportions in the two *Chaetoceros* species (**Fig. S2**).

Meanwhile, the enrichment process for 36:9 (unsaturation) varied among diatoms. The 36:9/36:x ratio rose in *C. gelidus* (from 50.6 to 67.9%, *p* < 0.001; **Table S3**) and tended to increase in *F. cylindrus* (from 48.4 to 63.6%, *p* > 0.05), indicating enhanced C16 desaturation within the growing C20/C16 pool. Conversely, in *C. neogracile* and *T. gravida*, the 36:9/36:x ratio remained stable between 10 and 0.3 μmol photons m^-2^ s^-1^, suggesting that 36:9 accumulation primarily reflected the overall accumulation of the C20/C16 pool. Nevertheless, the 36:9/36:6 ratio, reflecting C16 desaturation at a constant chain length, increased in *F. cylindrus*, *C. gelidus* and *T. gravida* (*p* ≤ 0.008), whereas in *C. neogracile* it increased down to 1 μmol photons m^-2^ s^-1^ before returning to its initial value at 0.3 μmol photons m^-2^ s^-1^ (**Fig. 5B**). Finally, *C. gelidus* remodelled the majority of this lipid class below 1 μmol photons m^-2^ s^-1^, unlike *F. cylindrus*, which already exhibited a high level of C20/C16 species at 10 μmol photons m^-2^ s^-1^.

#### The light decrease leads to an oversaturation of DGDG

Mean DGDG unsaturation increased as a smaller response than in MGDG but in the same direction for the four diatoms, with Δ*ui* of 0.32 in *F. cylindrus* and 0.09 in *C. neogracile* (ANOVA *p* ≤ 0.001) and to a smaller extent in *C. gelidus* and *T. gravida* with Δ*ui* = 0.04 and 0.09 respectively (ANOVA *p* = 0.044 and 0.018) (**Fig. S2**). However, DGDG abundance showed no common trend, decreasing at 0.3 µmol photons m^-2^ s^-1^ in *C. gelidus* (*p* = 0.014), increasing in *T. gravida* between 10 and 3 µmol photons m^-2^ s^-1^ (*p* = 0.006; lack of fit *p* = 0.013), and remaining unchanged in the other two species (**Fig. 4B**). Likewise, the MGDG:DGDG ratio was stable in *F. cylindrus*, tended to decrease in the two *Chaetoceros* species (regression *p* ≤ 0.048) and showed no monotonic response in *T. gravida* (**Fig. 5C**).

#### Declining irradiance depletes short-chain monounsaturated SQDG and promotes C20-SQDG in centrics

Beyond MGDG, SQDG 30:1 (14:0/16:1) was the only molecular species with a common response across all four diatoms, declining from 12.0 to 18.5% of total SQDG class at 10 μmol photons m^-2^ s^-1^ to 6.0 to 11.4% at 0.3 μmol photons m^-2^ s^-1^ (*p* < 0.001; **Fig. 5D and S3**). However, relative to the total glycerolipid pool, SQDG 30:1 decreased in *C. neogracile* (from 0.25 to 0.07%) and *C. gelidus* (from 0.50 to 0.12%) but remained stable in *F. cylindrus* (from 1.02 to 1.06%) and *T. gravida* (∼0.28% at both ends), where SQDG class expansion offset its relative depletion (**Table S3**). Its homolog PG 30:1 (14:0/16:1) also decreased but only in centrics, falling from 10.7 to 3.8% in *C. gelidus* and from 11.4 to 4.1% in *T. gravida* and only at 0.3 μmol photons m^-2^ s^-1^ in *C. neogracile* and remained stable in *F. cylindrus* (**Fig. 5E, Fig. S3**). In the three centrics, loss of SQDG 30:1 accompanied a broader shift towards longer and more unsaturated SQDG species, with an increased contribution of C20-containing molecules (**Fig. S3**). *F. cylindrus* lacked this shift, as about half of its SQDG already carried a C20 chain at the highest irradiance (vs. 6-22% in the centrics). Beyond the shared loss of SQDG 30:1, the other anionic PG behaved differently and became less unsaturated at 0.3 µmol photons m^-2^ s^-1^ in the two *Chaetoceros* species (possibly reflecting the bacterial contribution) and remained unchanged in *F. cylindrus* and *T. gravida* (**Fig. S3**). The SQDG:PG ratio showed no common response: it increased from 0.16 to 0.32 in *T. gravida* (*p* = 0.002), tended to increase in *F. cylindrus* (0.76 to 0.90, *p* = 0.11) and remained unchanged in the two *Chaetoceros* species (**Fig. 5F**).

#### Plastidial EPA enrichment occurs without depleting extraplastidial VLC-PUFA platforms

Across the whole irradiance range, two characteristics of the extraplastidial VLC-PUFA platform (PC, PE and DGTA/DGTS) were conserved. The first was that C20+ PUFA loaded in PC remained stable, at 71-80% of PC in *F. cylindrus*, 50-61% in *C. neogracile*, 58-65% in *C. gelidus* and 56-64% in *T. gravida* (**Fig. S4, Table S3**). Second, the PC consistently contained the majority of the C20+ PUFA chains in the platform, independent of irradiance: 98% in *F. cylindrus*, 67% in *T. gravida* and >99% in the two *Chaetoceros* (**Fig. 5G, Table S2**). Nevertheless, unlike galactolipids, the mean unsaturation of PC slightly decreased in *F. cylindrus* (from 3.56 to 3.31, *p* = 0.001; mainly between 10 and 3 μmol photons m^-2^ s^-1^), gradually in *C. neogracile* (from 2.85 to 2.41, *p* < 0.001), and at 0.3 μmol photons m^-2^ s^-1^ in *C. gelidus* (from 2.87 to 2.45, p < 0.001). In parallel, the whole lipidome EPA content (GC-FID) did not decline. It remained stable in *F. cylindrus* (38-39%) and *C. gelidus* (29.1-24.3%), while it increased in *T. gravida* (from 19.3 to 24.5 %, *p* < 0.001) and from 27.9 to 32.9% in *C. neogracile* (*p* = 0.034) between 10 and 1 μmol of photons m^-2^ s^-1^ (0.3 µmol photon m^-2^ s^-1^ excluded samples). Meanwhile, the DHA content remained below 5% in all diatoms. Thus, the plastidial C20 enrichment occurred without depleting or redirecting the C20+ pool of PC, PE and DGTA/DGTS, nor reducing total cellular EPA, which suggests that the two lipid production modules operate normally even under the lowest light intensity conditions.

#### TAG remodelling differs between F. cylindrus and the centric species

The relative TAG abundance slightly decreased to 1.2-3.2% of total glycerolipids in the three centrics, it remained invariant in *F. cylindrus* (**Fig. 4G**). In the centrics, the molecular composition changed with declining light irradiance: 52:8 (20:5-16:1-16:2) rose (*p* ≤ 0.016; **Fig. S5**) and the 52:7/52:8 ratio decreased at the same time (*p* ≤0.023; **Fig. 5H**), driving higher mean TAG unsaturation in *C. neogracile* and *T. gravida* (*p* ≤0.03; non-significant in *C. gelidus*). Conversely, in *F. cylindrus*, the 52:7/52:8 ratio remained unchanged (**Fig. 5H**), but the mean unsaturation degree of the TAGs decreased progressively (regression, p = 0.007) due to the loss of 52:9 and 52:10 species, alongside an increase in C16-rich TAGs. It nevertheless remained the highest of the four species.

## Discussion

### Polar diatom glycerolipidomes share a conserved architecture separating plastidal C16 desaturation from extraplastidal VLC-PUFA synthesis

Earlier fatty acid analyses of polar diatoms showed a non-uniform distribution among lipid fractions. In *Nitzschia cylindrus* (currently *F. cylindrus*), glycolipids and phospholipids differed in FA composition (Nichols *et al*., 1986), while Antarctic sea-ice diatoms (a mix of the pennate genera *Navicula sp.* and *Fragilariopsis sp.*) showed increased association of EPA with MGDG under low irradiance (Mock & Kroon, 2002a,b). However, this bulk analysis lacked the molecular-species resolution required to distinguish biosynthetic platform lipids from final molecular acceptors. In *P. tricornutum*, C16 acyl chains are desaturated *in situ* to 16:4 on plastidal glycerolipids, whereas C18 chains are elongated and desaturated to C20 and C22 PUFAs on PC, PE and DGTA before C20 products (primarily EPA) can return to the plastid (Abida *et al*., 2015; Dolch et al., 2017; Guéguen *et al*., 2024; Sérès *et al*., 2026).

Here, we extend this framework to four polar diatoms that differ markedly in lipid-class proportion, molecular-species composition and DHA accumulation, yet strictly retain the same spatial compartmentation. Across all species, DHA remains excluded from plastidal lipids, whereas 16:4 remains essentially excluded from PC, PE and DGTA/DGTS (**Fig. 2 and 3**). Conversely, extraplastidial platforms (PC, PE and DGTA/DGTS) carry biosynthetically coupled C20+ pairs (**Fig. 3**), confirming their role as platforms for the elongation and desaturation of VLC-PUFA prior to the export of C20 products (*e.g.* EPA) towards the chloroplast. The spatial characteristic shared by temperate and polar diatoms is therefore not a specific glycerolipid composition, but the underlying metabolic architecture, although our steady-state lipidomes (and under different temperature conditions) establish a compartmentalisation of metabolic pathways rather than acyl fluxes between compartments under specific conditions.

### Plastidial lipid adaptation to cold and low light converges on hyperunsaturated EPA-MGDG

The comparison of the polar lipidomes with *P. tricornutum* reveals that the cold-adapted glycerolipids cannot be explained exclusively by generalised hyperunsaturation of the membranes. DGDG and SQDG in cold-adapted strains are more unsaturated (**Table 1**), however, MGDG differs in its molecular species composition rather than in its mean unsaturation degree (**Table 1 and 2**), and PG is also less unsaturated. Thus, acyl-chain length and acyl pairing contribute, alongside the number of double bonds, to the regulation of membrane properties. Shorter acyl chains, like increased unsaturation, lower the melting temperature of the bilayer (Sandercock & Russell, 1980), as illustrated by the shorter and more unsaturated SQDG of the three open water centric species. PG illustrates the limitations of the unsaturation index *ui* as a direct proxy for membrane fluidity. In the PG 36:6 (20:5/16:1) of *P. tricornutum*, it has been proposed that the *sn*-2 16:1 chain corresponds to the Δ3-trans-16:1 produced by PtFAD4, an enzyme which is not cold-activated (Sérès et al., 2025), and a trans double bond perturbs acyl-chain packing less than a cis bond, acting similarly to a saturated 16:0 chain (Roach et al., 2004). Although our analytical method cannot determine the position or geometry of double bonds, the higher *ui* value for PG in *P. tricornutum* may overestimate the corresponding difference in terms of membrane disorder. Thus, homeoviscous acclimation in diatoms is probably better described by class-specific combinations of chain length, acyl pairing and degree of unsaturation than by uniform overall hyper-unsaturation.

In this heterogeneous context, the four polar diatoms remodelled MGDG in the same way as irradiance declined, replacing C16/C16 species with C20/C16 species and enriching the 36:9 (20:5/16:4) pool, significantly in the three centrics and as a trend in *F. cylindrus*, where 36:9 already dominated at 10 µmol photons m^-2^ s^-1^. As 16:4 originates from the terminal desaturation of C16 within the chloroplast and EPA from the extraplastidial compartment (Guéguen *et al*., 2024; Sérès *et al*., 2026), the light scarcity therefore favours an MGDG configuration that combines the products of both modules.

The molecular species-level characterization allows the identification of two distinct processes involved in this enrichment: increased transport of C20 acyls (*e.g.* EPA) to the MGDG common to all four strains, whereas additional desaturation of the C16 partner is evident in *C. gelidus*, suggested in *F. cylindrus*, but undetectable within the expanding C20/C16 pool in *C. neogracile* and *T. gravida*. The transport of precursors (*e.g.* EPA) and the terminal unsaturation processing of C16 (*e.g.* 16:4) therefore constitute distinct components of low-light acclimation. Studies on the total fatty acid pool had previously anticipated this distinction without, however, resolving it: low irradiance increased EPA associated with MGDG in Antarctic sea ice diatoms (Mock & Kroon, 2002a,b) and in mesocosms probably limited by light and dominated by diatoms, though without reporting a concomitant increase in C16 unsaturation (*e.g.* 16:4) (Mayzaud et al., 1990). However, this increase in PUFAs under low irradiance does not appear to be universal across the entire diversity of diatoms (Mortensen *et al*., 1988; Ying *et al*., 2001; Spilling *et al*., 2021).

Finally, the 20:5/16:4 configuration is not specific to low light levels. It is abundant in *P. tricornutum* under standard conditions (Yongmanitchai & Ward, 1993) and becomes highly enriched during cold acclimation (Sérès *et al*., 2025), which is in line with the co-accumulation of 16:4 and 20:5 at sub-zero temperatures, as reported in Antarctic sea-ice diatoms (Teoh *et al*., 2004, 2013). In *F. cylindrus*, the 20:5/16:4 configuration extends beyond the MGDG into the DGDG and SQDG, as is observed in *P. tricornutum* acclimated after four days at 10 °C, where 16:4 extends from the MGDG to the DGDG, despite different light levels (Sérès *et al*., 2025). Thus, the 20:5/16:4-rich MGDG is not a specific marker of cold or extremely low light levels, but a recurrent molecular configuration favoured under challenging environmental conditions, likely to affect thylakoid function.

### Buffered extraplastidial C20+-PUFA platforms sustain plastidial EPA import down to extreme low light

The restructuring of plastidial lipids with EPA incorporation in response to the light decline cannot be interpreted as a simple transfer of a limited pool of C20+ towards the plastid. Across the light gradient, the total EPA pool remained stable in *F. cylindrus*, *C. neogracile* and *C. gelidus* while it increased in *T. gravida* between 10 and 1 µmol photons m^-2^ s^-1^. Across all species and the light range, PC remains highly enriched in C20+ PUFAs and the partitioning of C20+ acyl between PC, PE and DGTA/DGTS shows no consistent shift. The spatial organisation of PUFA biosynthesis found in *P. tricornutum* extends to the four polar diatoms: EPA synthesised on extraplastidial platforms is returned to the plastid for incorporation into MGDG and DGDG. Steady-state lipid measurements do not directly assess acyl fluxes; however, the absence of any C20+ PUFA decrease outside the plastid, combined with the compartmentation described above, suggests that PC, PE and DGTA/DGTS constitute a continuously renewed transit pool of PUFA supplying the plastidial restructuring, even at the lowest irradiance. However, maintenance of this C20+ extraplastidial pool does not imply a fixed molecular composition of endomembrane lipids. Unlike in the plastidial module, PC unsaturation decreases at the lowest light levels in *F. cylindrus*, *C. neogracile* and *C. gelidus* (PC-*ui*; **Table S4**), indicating a change in acyl chain pairing rather than a loss of C20+ chains. Thus, although linked by EPA transfer, the plastidial and extraplastidial modules independently regulate their unsaturation degree, consistent with their divergent dynamics under cold and dark conditions in *P. tricornutum* (Sérès *et al*., 2025).

The TAG modulation also underlines compartment-specific control. As irradiance decreases, the TAG unsaturation degree decreases in *F. cylindrus*, but increases in the three centric species, despite a common trend of MGDG towards a 20:5/16:4 composition. This divergence between storage and thylakoid lipids suggests that the distribution of acyl chains in the molecular composition is not determined only by the overall availability of EPA. Furthermore, since *F. cylindrus* TAGs are always significantly richer in PUFA than those of the centrics, this sympagic diatom can be distinguished by the nutritional quality of its neutral lipid reserves for grazers, although TAGs represent less than 11% of the total glycerolipids under these conditions.

Finally, the persistence of high EPA levels under low light conditions may be physiologically and ecologically relevant. In Antarctic sympagic diatoms, EPA enrichment associated with MGDG under low light conditions is correlated with higher rates of electron transport at photosystem II (Mock & Kroon, 2002a,b), whereas high irradiance reduces the relative abundance of PUFA (particularly EPA) in natural algal communities in Arctic sea ice or open water (Leu *et al*., 2010, 2011, 2026).

### Plastidial remodelling persists as irradiance approaches the lower limit for cell division

In *P. tricornutum*, the plastidial FAD6 Δ12-desaturase catalyses the desaturation of 16:1 to 16:2 and relies on a ferredoxin-dependent electron transfer system (Domergue *et al*., 2003). Furthermore, the conversion of C20/C16 MGDG towards its terminal 20:5/16:4 form is inhibited in prolonged darkness (4 days; Sérès et al., 2025) indicating that this terminal plastidial desaturation process is light-dependent. In *F. cylindrus*, the light compensation point for cell division is estimated to be at 0.18 ± 0.11 µmol photons m^-2^ s^-1^ where photosynthetic machinery is actively maintained (Plassart *et al*., 2026). All four strains studied here continue to reorganise their plastidial glycerolipids down to 0.3 µmol photons m^-2^ s^-1^, suggesting that their phototrophic metabolism and chloroplast integrity are maintained despite the extreme light limitation, in contrast to the transition into a catabolic state characteristic of prolonged darkness.

However, a reduction in division rates increases the lifetime of membrane lipids, which could allow for more extensive progression of the sequential desaturation steps without necessarily increasing plastidial enzyme activity. Our steady-state measurements cannot distinguish this kinetic effect from the active regulation of enzyme activity. Future measurement of lipid fluxes, coupled with RNA expression analyses or the activity of candidate enzymes, will be required to elucidate these processes.

### Conserved molecular responses indicates shared enzymatic control points

The recurrence of the same molecular changes across four glycerolipidomes, as otherwise distinct, narrows the biochemical steps targeted by declining irradiance and highlights two candidate control points. Since both SQDG and PG are synthesised from a common plastidial pool of phosphatidic acid, the simultaneous decrease in 30:1 SQDG (in all four species) and 30:1 PG (in *C. gelidus* and *T. gravida*) suggests that acyl-chain production and/or selection is regulated by plastidial acyltransferases upstream of polar group addition and could constitute the first control point. In *P. tricornutum*, the functional diversification of plastidial ATS2 (GPT and LPAAT) enzymes alters the molecular-species composition of membrane lipids (You *et al*., 2024), and the *F. cylindrus* GPAT and LPAAT homologues are direct candidates (**Table S4**). A second control point occurs at the interface between extraplastidial EPA supply and plastidial galactolipid assembly. The conserved shift of MGDG across all diatoms towards 20:5-containing MGDG species identifies a second control point at the interface between extraplastidial EPA supply and plastidial galactolipid assembly. In *P. tricornutum*, distinct MGDG synthase isoforms (MGDα, β and γ) access separate diacylglycerol (DAG) pools (Guéguen et al., 2024). In polar diatoms, preferential directing of C20:5/C16:x DAG by specific MGD isoforms, such as the two *F. cylindrus* homologues identified (**Table S4**), may have been selected, explaining both their high basal C20:5/C16 MGDG content and its further enrichment under low light. Once assembled into MGDG, the C16 acyl chain is desaturated toward 16:4 to a taxon-specific extent by plastidial desaturases, constituting a third control point (*F. cylindrus* homologues listed in **Table S4**). Together, plastidial PA assembly, selective incorporation of EPA-rich DAG into MGDG, and subsequent C16 desaturation define three candidate control points explaining how a conserved low-light remodeling operates across divergent polar diatom lipidomes. Further molecular studies of these control points and candidate genes will be necessary to elucidate these mechanisms.

## Conclusion

This study demonstrates that polar diatoms combine extensive taxon-specific lipidome diversity but, with a strictly conserved metabolic architecture separating plastidial C16 desaturation from extraplastidial C20+ synthesis. Under decreasing light conditions, this common structure induces a convergent remodelling: rather than uniformly increasing membrane unsaturation, all four species coordinate precursor selection, extraplastidial EPA routing, and plastidial desaturation to enrich C20/C16-PUFA MGDG while depleting SQDG and PG 30:1. And, this machinery remains actively engaged down to 0.3 μmol photons m^-2^ s^-1^, near the minimum light threshold for phototrophic growth. Extreme light limitation therefore represents a distinct, regulated phase of thylakoid acclimation rather than a passive metabolic shutdown along the transition toward the polar night. Beyond identifying C20/C16 -PUFA MGDG as a privileged thylakoid membrane within decreasing light, these results establish irradiance as a critical driver of the biochemical interface linking primary producers to polar trophic networks (Geoffroy *et al*., 2026). Resolving the biophysical role of this membrane restructuring, its persistence into complete darkness, and the robustness of the C20/C16 MGDG to SQDG 30:1 ratio as an *in situ* metalipidomic signature will be key to understanding how diatoms navigate the extreme seasonal light regimes of polar oceans.

## Acknowledgements

This work was supported by the Human Frontiers Science Programme (HFSP Trapped-In-Ice), the French National Research Agency (GRAL Labex ANR-10-LABEX-04, EUR CBS ANR-17-EURE-0003, CDP SnowCosm ANR-15-IDEX-0002, DIM ANR-21-CE02-0021), Institut Carnot 3BCAR, Natural Sciences and Engineering Research Council of Canada Discovery Grant (M.B.), Canada First Research Excellence Fund (M.B.) and the Fondation BNP Paribas Climate & Biodiversity Initiative (C.B.). The LIPANG (Lipid analysis in Grenoble) platform is supported by the Rhône-Alpes Region, the fonds FEDER, and GRAL, financed within the University Grenoble Alpes graduate school (Ecoles Universitaires de Recherche) CBH-EUR-GS (ANR-17-EURE-0003). We used Claude Sonnet for code editing and DeepL Translate for translation assistance. All outputs were verified by the authors and were not used to produce or interpret the scientific results. The authors would like to thank Sylvaine Roy for developing the software used to reprocess the lipid data.

## Author contributions

EM, MB and CB designed the research. AP, SG, LB, FB, LP, M Schilling, M Simon, ML and JJ collected the data. AP, RB, JJ and EM analysed the data. AP, RB and EM involved in writing, original draft. All co-authors involved in writing, review and editing.

## Data availability

All lipidomic data supporting this study are provided as Source Data. Source Data 1 gives the total fatty acid composition of the four polar diatoms by GC-FID, one sheet per species. Source Data 2 gives the LC-MS/MS quantification for each species (one file per species: *F. cylindrus*, *C. neogracile*, *C. gelidus*, *T. gravida*), with a sheet for lipid classes and one sheet per lipid class for molecular species; each sheet reports the three biological replicates individually, at each irradiance, together with the legend describing the processing rules. The reference glycerolipidome of *P. tricornutum* is that of Abida et al. (2015), corrected as in Guéguen et al. (2024), and is not redistributed here. Gene identifiers refer to the *F. cylindrus* genome annotation of (Mock *et al*., 2017) hosted at the JGI Genome Portal; all identifiers used, with the corresponding *P. tricornutum* queries, alignment scores and expression values, are listed in **Table S4**. The Python scripts that generate Figs 2-5, Figs S1-S5 and Tables S2 and S4 from the Source Data files and Table S1 are available, together with these input files, at Zenodo (DOI: 10.5281/zenodo.23361824).

## Abbreviations

DGDG: Digalactosyl diacylglycerol
DGTA: Diacylglycerylhydroxymethyl-N,N,N-trimethyl-β-alanine
DGTS: Diacylglyceryl-N,N,N-trimethylhomoserine
DHA: Docosahexaenoic acid
EPA: Eicosapentaenoic acid
ER: Endoplasmic reticulum
FA: Fatty Acid
MGDG: Monogalactosyl diacylglycerol
NPQ: Non-photochemical quenching
PA: Phosphatidic acid
PC: Phosphatidylcholine
PE: Phosphatidylethanolamine
PG: Phosphatidylglycerol
PUFA: Polyunsaturated fatty acid
SQDG: Sulfoquinovosyl diacylglycerol
TAG: Triacylglycerol
VLC-PUFA: Very Long-Chain Polyunsaturated fatty acid

## Bibliography

Abida H, Dolch L-J, Meï C, Villanova V, Conte M, Block MA, Finazzi G, Bastien O, Tirichine L, Bowler C, et al. 2015. Membrane Glycerolipid Remodeling Triggered by Nitrogen and Phosphorus Starvation in *Phaeodactylum tricornutum*. Plant Physiology 167: 118–136.

Amiraux R, Archambault P, Moriceau B, Lemire M, Babin M, Memery L, Massé G, Tremblay J-E. 2021. Efficiency of sympagic-benthic coupling revealed by analyses of n-3 fatty acids, IP25 and other highly branched isoprenoids in two filter-feeding Arctic benthic molluscs: Mya truncata and Serripes groenlandicus. Organic Geochemistry 151: 104160.

Ardyna M, Arrigo KR. 2020. Phytoplankton dynamics in a changing Arctic Ocean. Nature Climate Change 10: 892–903.

Babin M, Deming JW, Maréchal E, Rapp JZ, Rysgaard S, Vancoppenolle M. 2026. Life in the Frozen Ocean. Annual Review of Marine Science 18: 275–299.

Balzano S, Percopo I, Siano R, Gourvil P, Chanoine M, Marie D, Vaulot D, Sarno D. 2017. Morphological and genetic diversity of Beaufort Sea diatoms with high contributions from the *Chaetoceros neogracilis* species complex (M Wood, Ed.). Journal of Phycology 53: 161–187.

Baird P. 2022. Diatoms and fatty acid production in Arctic and estuarine ecosystems—a reassessment of marine food webs, with a focus on the timing of shorebird migration. Marine Ecology Progress Series 688: 173–196.

Benoît-Gagné M, Dutkiewicz S, Deschepper I, Dufresne C, Dumont D, Larouche R, Mémery L, Olivier G, Maps F. 2024. Exploring controls on the timing of the phytoplankton bloom in western Baffin Bay, Canadian Arctic. Elem Sci Anth 12: 00008.

Booth BC, Larouche P, Bélanger S, Klein B, Amiel D, Mei Z-P. 2002. Dynamics of Chaetoceros socialis blooms in the North Water. Deep Sea Research Part II: Topical Studies in Oceanography 49: 5003–5025.

Boudière L, Michaud M, Petroutsos D, Rébeillé F, Falconet D, Bastien O, Roy S, Finazzi G, Rolland N, Jouhet J, et al. 2014. Glycerolipids in photosynthesis: Composition, synthesis and trafficking. Biochimica et Biophysica Acta (BBA) -Bioenergetics 1837: 470–480.

Castellani G, Veyssière G, Karcher M, Stroeve J, Banas SN, Bouman AH, Brierley SA, Connan S, Cottier F, Große F, et al. 2022. Shine a light: Under-ice light and its ecological implications in a changing Arctic Ocean. Ambio 51: 307–317.

Chitkara C, Juul-Pedersen T, Krawczyk D, Søreide JE, Vader A, Gradinger R, Hs Winding M, Vonnahme TR. 2024. Seasonality in phytoplankton communities and production in three Arctic fjords across a climate gradient. Progress in Oceanography: 103317.

Cohen JH, Berge J, Moline MA, Johnsen G, Zolich AP. 2020. Light in the Polar Night. In: Berge J, Johnsen G, Cohen JH, eds. Advances in Polar Ecology. POLAR NIGHT Marine Ecology. Cham: Springer International Publishing, 37–66.

Croteau D, Guérin S, Savoie M, Donaher N, M. Amirian M, Babin M, Campbell DA, Lavaud J. 2026. Nonphotochemical quenching and beyond: multi-layered photoprotection shapes light-stress tolerance across seasonal niches in Arctic diatoms. Frontiers in Photobiology 3: 1745893.

Croteau D, Lacour T, Schiffrine N, Morin P, Forget M, Bruyant F, Ferland J, Lafond A, Campbell DA, Tremblay J, et al. 2022. Shifts in growth light optima among diatom species support their succession during the spring bloom in the Arctic. Journal of Ecology 110: 1356–1375.

Dolch L-J, Maréchal E. 2015. Inventory of Fatty Acid Desaturases in the Pennate Diatom Phaeodactylum tricornutum. Marine Drugs 13: 1317–1339.

Dolch L-J, Rak C, Perin G, Tourcier G, Broughton R, Leterrier M, Morosinotto T, Tellier F, Faure J-D, Falconet D, et al. 2017. A Palmitic Acid Elongase Affects Eicosapentaenoic Acid and Plastidial Monogalactosyldiacylglycerol Levels in Nannochloropsis. Plant Physiology 173: 742–759.

Domergue F, Spiekermann P, Lerchl J, Beckmann C, Kilian O, Kroth PG, Boland W, Zähringer U, Heinz E. 2003. New Insight into *Phaeodactylum tricornutum* Fatty Acid Metabolism. Cloning and Functional Characterization of Plastidial and Microsomal Δ12-Fatty Acid Desaturases,. Plant Physiology 131: 1648–1660.

Duerksen SW, Thiemann GW, Budge SM, Poulin M, Niemi A, Michel C. 2014. Large, Omega-3 Rich, Pelagic Diatoms under Arctic Sea Ice: Sources and Implications for Food Webs (A Poulain, Ed.). PLoS ONE 9: e114070.

García LM, Gradinger R, Campbell K, Lange BA, Osanen JE, Forgereau ZL, Leu E, Assmy P. 2026. Broad photoacclimation strategies in Arctic sea-ice diatoms revealed by species-specific growth responses to different light conditions. Elem Sci Anth 14: 00053.

Geoffroy M, Polyakov I, Reigstad M, Acinas SG, Amiraux R, Angot H, Ardyna M, Babin M, Bowler C, Couet D, et al. 2026. Oceanography, biogeochemical cycles, and biodiversity in the Central Arctic Ocean: Current state of knowledge and research directions for the Tara Polaris expeditions. Elem Sci Anth 14: 00027.

Goss R, Latowski D. 2020. Lipid Dependence of Xanthophyll Cycling in Higher Plants and Algae. Frontiers in Plant Science 11: 455.

Gosselin M, Levasseur M, Wheeler PA, Horner RA, Booth BC. 1997. New measurements of phytoplankton and ice algal production in the Arctic Ocean. Deep Sea Research Part II: Topical Studies in Oceanography 44: 1623–1644.

Guéguen N, Sérès Y, Cicéron F, Gros V, Si Larbi G, Falconet D, Deragon E, Gueye SD, Le Moigne D, Schilling M, et al. 2024. Monogalactosyldiacylglycerol synthase isoforms play diverse roles inside and outside the diatom plastid. The Plant Cell 36: 5023–5049.

Hancke K, Lund-Hansen LC, Lamare ML, Højlund Pedersen S, King MD, Andersen P, Sorrell BK. 2018. Extreme Low Light Requirement for Algae Growth Underneath Sea Ice: A Case Study From Station Nord, NE Greenland. Journal of Geophysical Research: Oceans 123: 985–1000.

Henderson RJ, Hegseth EN, Park MT. 1998. Seasonal variation in lipid and fatty acid composition of ice algae from the Barents Sea. Polar Biology 20: 48–55.

Holm HC, Fredricks HF, Bent SM, Lowenstein DP, Ossolinski JE, Becker KW, Johnson WM, Schrage K, Van Mooy BAS. 2022. Global ocean lipidomes show a universal relationship between temperature and lipid unsaturation. Science 376: 1487–1491.

Hoppe CJM. 2022. Always ready? Primary production of Arctic phytoplankton at the end of the polar night. Limnology and Oceanography Letters 7: 167–174.

Joli N, Concia L, Mocaer K, Guterman J, Laude J, Guerin S, Sciandra T, Bruyant F, Ait-Mohamed O, Beguin M, et al. 2024. Hypometabolism to survive the long polar night and subsequent successful return to light in the diatom *Fragilariopsis cylindrus*. New Phytologist 241: 2193–2208.

Jouhet J, Lupette J, Clerc O, Magneschi L, Bedhomme M, Collin S, Roy S, Maréchal E, Rébeillé F. 2017. LC-MS/MS versus TLC plus GC methods: Consistency of glycerolipid and fatty acid profiles in microalgae and higher plant cells and effect of a nitrogen starvation (I-F Chang, Ed.). PLOS ONE 12: e0182423.

Kennedy F, Martin A, Bowman JP, Wilson R, McMinn A. 2019. Dark metabolism: a molecular insight into how the Antarctic sea-ice diatom *Fragilariopsis cylindrus* survives long-term darkness. New Phytologist 223: 675–691.

Lafond A, Leblanc K, Quéguiner B, Moriceau B, Leynaert A, Cornet V, Legras J, Ras J, Parenteau M, Garcia N, et al. 2019. Late spring bloom development of pelagic diatoms in Baffin Bay (JW Deming and C Michel, Eds). Elementa: Science of the Anthropocene 7: 44.

Lepetit B, Goss R, Jakob T, Wilhelm C. 2012. Molecular dynamics of the diatom thylakoid membrane under different light conditions. Photosynthesis Research 111: 245–257.

Lepetit B, Volke D, Gilbert M, Wilhelm C, Goss R. 2010. Evidence for the Existence of One Antenna-Associated, Lipid-Dissolved and Two Protein-Bound Pools of Diadinoxanthin Cycle Pigments in Diatoms. Plant Physiology 154: 1905–1920.

Leu E, Campbell K, Fahl K, Brown T, Welteke N, Graeve M. 2026. Stage of bloom succession drives trophic marker variability in sea ice algal communities in Hudson Bay. Canadian Journal of Fisheries and Aquatic Sciences 83: 1–28.

Leu E, Falk-Petersen S, Kwaśniewski S, Wulff A, Edvardsen K, Hessen DO. 2006. Fatty acid dynamics during the spring bloom in a High Arctic fjord: importance of abiotic factors versus community changes. Canadian Journal of Fisheries and Aquatic Sciences 63: 2760–2779.

Leu E, Mundy CJ, Assmy P, Campbell K, Gabrielsen TM, Gosselin M, Juul-Pedersen T, Gradinger R. 2015. Arctic spring awakening - Steering principles behind the phenology of vernal ice algal blooms. Progress in Oceanography 139: 151–170.

Leu E, Wiktor J, Søreide J, Berge J, Falk-Petersen S. 2010. Increased irradiance reduces food quality of sea ice algae. Marine Ecology Progress Series 411: 49–60.

Mayzaud P, Claustre H, Augier P. 1990. Effect of variable nutrient supply on fatty acid composition of phytoplankton grown in an enclosed experimental ecosystem. Marine Ecology Progress Series 60: 123–140.

Mock T, Gradinger R. 1999. Determination of Arctic ice algal production with a new in situ incubation technique. Marine Ecology Progress Series 177: 15–26.

Mock T, Kroon BMA. 2002a. Photosynthetic energy conversion under extreme conditions—I: important role of lipids as structural modulators and energy sink under N-limited growth in Antarctic sea ice diatoms. Phytochemistry 61: 41–51.

Mock T, Kroon BMA. 2002b. Photosynthetic energy conversion under extreme conditions—II: the significance of lipids under light limited growth in Antarctic sea ice diatoms. Phytochemistry 61: 53–60.

Morgan-Kiss RM, Priscu JC, Pocock T, Gudynaite-Savitch L, Huner NPA. 2006. Adaptation and Acclimation of Photosynthetic Microorganisms to Permanently Cold Environments. Microbiology and Molecular Biology Reviews 70: 222–252.

Mortensen SH, Børsheim KY, Rainuzzo J, Knutsen G. 1988. Fatty acid and elemental composition of the marine diatom Chaetoceros gracilis Schütt. Effects of silicate deprivation, temperature and light intensity. Journal of Experimental Marine Biology and Ecology 122: 173–185.

Nagao R, Kato K, Suzuki T, Ifuku K, Uchiyama I, Kashino Y, Dohmae N, Akimoto S, Shen J-R, Miyazaki N, et al. 2019. Structural basis for energy harvesting and dissipation in a diatom PSII–FCPII supercomplex. Nature Plants 5: 890–901.

Nichols PD, Palmisano AC, Smith GA, White DC. 1986. Lipids of the antarctic sea ice diatom Nitzschia cylindrus. Phytochemistry 25: 1649–1653.

Petroutsos D, Amiar S, Abida H, Dolch L-J, Bastien O, Rébeillé F, Jouhet J, Falconet D, Block MA, McFadden GI, et al. 2014. Evolution of galactoglycerolipid biosynthetic pathways – From cyanobacteria to primary plastids and from primary to secondary plastids. Progress in Lipid Research 54: 68–85.

Pi X, Zhao S, Wang W, Liu D, Xu C, Han G, Kuang T, Sui S-F, Shen J-R. 2019. The pigment-protein network of a diatom photosystem II–light-harvesting antenna supercomplex. Science 365: eaax4406.

Pierella Karlusich JJ, Cosnier K, Zinger L, Henry N, Nef C, Bernard G, Scalco E, Dvorak E, Tara Oceans Coordinators, Acinas SG, et al. 2025. Patterns and drivers of diatom diversity and abundance in the global ocean. Nature Communications 16: 3452.

Plassart A, Joli N, Sivaram S, Guérin S, Bruyant F, Forget M-H, Bowler C, Babin M. 2026. Paradoxical energetics in the polar diatom *Fragilariopsis cylindrus* exposed to extreme low light. Plant Physiology 202: kiag719.

Randelhoff A, Lacour L, Marec C, Leymarie E, Lagunas J, Xing X, Darnis G, Penkerc’h C, Sampei M, Fortier L, et al. 2020. Arctic mid-winter phytoplankton growth revealed by autonomous profilers. Science Advances 6: eabc2678.

Reuss N, Poulsen L. 2002. Evaluation of fatty acids as biomarkers for a natural plankton community. A field study of a spring bloom and a post-bloom period off West Greenland. Marine Biology 141: 423–434.

Roach C, Feller SE, Ward JA, Shaikh SR, Zerouga M, Stillwell W. 2004. Comparison of *Cis* and *Trans* Fatty Acid Containing Phosphatidylcholines on Membrane Properties. Biochemistry 43: 6344–6351.

Schmidt K, Graeve M, Hoppe CJM, Torres-Valdes S, Welteke N, Whitmore LM, Anhaus P, Atkinson A, Belt ST, Brenneis T, et al. 2024. Essential omega-3 fatty acids are depleted in sea ice and pelagic algae of the Central Arctic Ocean. Global Change Biology 30: e17090.

Sérès Y, Serbutoviez-Verville C, Bonnarde R, Schilling M, Simon M, Salvaing J, Jouhet J, Maréchal E, Amato A. 2025. Decoupling of plastid and endomembrane homeoviscous response to low temperature and darkness in Phaeodactylum tricornutum. BMC Plant Biology 25: 1436.

Sérès Y, Serbutoviez-Verville C, Maréchal E, Amato A. 2026. The life cycle of fatty acids in oleaginous stramenopiles: from synthesis to maturation and beyond. BMC Plant Biology 26: 964.

Simionato D, Block MA, La Rocca N, Jouhet J, Maréchal E, Finazzi G, Morosinotto T. 2013. The Response of Nannochloropsis gaditana to Nitrogen Starvation Includes De Novo Biosynthesis of Triacylglycerols, a Decrease of Chloroplast Galactolipids, and Reorganization of the Photosynthetic Apparatus. Eukaryotic Cell 12: 665–676.

Smith R, Jouhet J, Gandini C, Nekrasov V, Marechal E, Napier JA, Sayanova O. 2021. Plastidial acyl carrier protein Δ9-desaturase modulates eicosapentaenoic acid biosynthesis and triacylglycerol accumulation in *Phaeodactylum tricornutum*. The Plant Journal 106: 1247–1259.

Spilling K, Seppälä J, Schwenk D, Rischer H, Tamminen T. 2021. Variation in the fatty acid profiles of two cold water diatoms grown under different temperature, light, and nutrient regimes. Journal of Applied Phycology 33: 1447–1455.

Teoh M-L, Chu W-L, Marchant H, Phang S-M. 2004. Influence of culture temperature on the growth, biochemical composition and fatty acid profiles of six Antarctic microalgae. Journal of Applied Phycology 16: 421–430.

Teoh M-L, Phang S-M, Chu W-L. 2013. Response of Antarctic, temperate, and tropical microalgae to temperature stress. Journal of Applied Phycology 25: 285–297.

Van Leeuwe MA, Tedesco L, Arrigo KR, Assmy P, Campbell K, Meiners KM, Rintala J-M, Selz V, Thomas DN, Stefels J. 2018. Microalgal community structure and primary production in Arctic and Antarctic sea ice: A synthesis (JW Deming, Ed.). Elementa: Science of the Anthropocene 6: 4.

Volpe C, Büchel C. 2024. Function, Structure and Organization of Light-Harvesting Proteins in Diatoms. In: Goessling JW, Serôdio J, Lavaud J, eds. Diatom Photosynthesis. Wiley, 191–215.

Wada H, Murata N. 2007. The essential role of phosphatidylglycerol in photosynthesis. Photosynthesis Research 92: 205–215.

Wang W, Yu L-J, Xu C, Tomizaki T, Zhao S, Umena Y, Chen X, Qin X, Xin Y, Suga M, et al. 2019. Structural basis for blue-green light harvesting and energy dissipation in diatoms. Science 363: eaav0365.

Ying L, Kang-sen M, Shi-chun S, Dao-zhan Y. 2001. Effect of light intensity on the total lipid and fatty acid composition of six strains of marine diatoms. Chinese Journal of Oceanology and Limnology 19: 249–254.

Yongmanitchai W, Ward OP. 1993. Positional distribution of fatty acids, and molecular species of polar lipids, in the diatom Phaeodactylum tricornutum. Journal of General Microbiology 139: 465–472.

You L, Połońska A, Jasieniecka-Gazarkiewicz K, Richard F, Jouhet J, Maréchal E, Banaś A, Hu H, Pan Y, Hao X, et al. 2024. Two plastidial lysophosphatidic acid acyltransferases differentially mediate the biosynthesis of membrane lipids and triacylglycerols in *Phaeodactylum tricornutum*. New Phytologist 241: 1543–1558.

